# An intersection between retinoic acid signaling and GATA6 regulates pancreatic endocrine specification and function

**DOI:** 10.64898/2026.12.10.772994

**Authors:** Jimena Alvarez-Castanon, Manuj Bandral, Kristen L. Wells, Dylan Sarbaugh, Paul Gadue, David S. Lorberbaum

**Affiliations:** Department of Pharmacology, University of Michigan Medical School, Ann Arbor, MI, USA; Caswell Diabetes Institute, University of Michigan Medical School, Ann Arbor, MI, USA; Barbara Davis Center for Diabetes, University of Colorado Anschutz Medical Campus, Aurora, CO, USA; Molecular, Cellular, and Developmental Biology, University of Colorado, Boulder, CO, USA; Center for Cellular and Molecular Therapeutics, The Children’s Hospital of Philadelphia, Philadelphia, PA, USA; Department of Pathology and Laboratory Medicine, The Children’s Hospital of Philadelphia and the Perelman School of Medicine, University of Pennsylvania, Philadelphia, PA, USA

## Abstract

Retinoic acid (RA) signaling is essential for multiple developmental processes, including appropriate pancreas formation. Previously, we explored the role of RA signaling during endocrine specification and found it impairs β-cell differentiation and induces ectopic expression of δ cell genes. Here, we expand on potential RA interacting partners that are conserved across developmental processes by focusing on GATA factors, whose pancreatic roles are less conserved between human and mice. By disrupting RA signaling and knocking out GATA6 within the *Neurog3*-expressing endocrine progenitor population, we impaired endocrine specification during development and leveraged our in-house human stem cell (SC) differentiation protocol to demonstrate that RARα, a major transcriptional regulator of RA signaling, interacts with GATA6 during human pancreatic endocrine progenitor specification. Interestingly, compound mutant mice are born with mild hyperglycemia, although these defects resolve during islet maturation and into adulthood. Together, we have identified a novel interaction between RA signaling and GATA6 important for regulating endocrine progenitor specification that is likely conserved between mice and human pancreas development.

## Introduction

Retinoic acid (RA) signaling is a highly conserved signaling pathway with diverse roles spanning development and adult cellular maintenance (Bandral et al., 2025). While there are many tissue specific variants of pathway components and diverse sets of target genes among tissues, the basic mechanisms by which this pathway functions are mostly the same. The pathway requires Vitamin A (retinol) ingestion and once in the blood, retinol-binding proteins shuttles it to the cell where it enters the cytoplasm through the STRA6 receptor. Inside the cell, an array of oxidative steps convert retinol to its active compound, retinoic acid, which then can enter the nucleus and activate target genes via RAR and RXR transcription factors and aided by numerous nuclear co-activators and repressors (Bandral et al., 2025, Berenguer and Duester, 2022).

We have previously reported that inhibition of RA signaling within pancreatic endocrine progenitors (EPs) leads to disrupted endocrine specification and glucose intolerance in mice, along with reduced CPEP+ cells in human stem cell (SC) derived β-like cell differentiations (Lorberbaum et al., 2020). To follow up on these findings, we used a similar strategy to investigate potential interacting partners of RA signaling during islet specification to further explore RA’s role in pancreas development. One common transcription factor family that has been observed to have crosstalk with RA through many different organ systems and developmental contexts, is the GATA family. For instance, GATA4 is induced by RA signaling in the heart (Arceci et al., 1993) and GATA6 is induced by RA in an ES model of urothelial epithelial cells from the urinary bladder (Mauney et al., 2010). In addition, GATA3 DNA occupancy in models of breast cancer significantly overlaps with RARα bound regions, suggesting a coordinated interaction (Hua et al., 2009). Furthermore, GATA3 and RALDH2 of the RA pathway are both required to specify the endoderm derived urinary tract (Chia et al., 2011).

While these reported interactions indicate these factors are important and likely working together in these diverse contexts derived from several distinct germ layers, few studies have directly examined the interaction between RA signaling and the most relevant pancreas GATA family members, GATA4 and GATA6 (Decker et al., 2006). Deletion of either GATA factor in the developing pancreas leads to mild defects, but simultaneous deletion of both GATA4 and GATA6 in PDX1 progenitors leads to pancreas agenesis, demonstrating their importance in pancreas development (Xuan et al., 2012, Carrasco et al., 2012). However, heterozygous mutations in either gene result in relatively minor phenotypes, which is in direct contrast to what has been observed in humans carrying mutations in GATA6. More than 50% of pancreas agenesis cases observed in humans are caused by haploinsufficient GATA6 mutations with variable penetrance (Allen et al., 2011). Heterozygous mutations in GATA6 in mice, on the other hand, result in no pancreatic phenotype (Xuan et al., 2012, Carrasco et al., 2012). The discrepancy between mouse and human development is not completely understood, however several studies using human SC derived pancreatic islets (SC-islets) indicate that loss of GATA factors does not cause pancreas intrinsic defects suggesting that there are background modifiers, non-autonomous defects, or environmental differences that contribute to pancreas agenesis phenotypes that have been identified in the population (Kishore et al., 2020, Chia et al., 2019, Tiyaboonchai et al., 2017, Shi et al., 2017). With this in mind, the potential interactions between GATA6 and other factors could address the discrepancy between mouse and human. In particular, a previous study from the Gadue group has already demonstrated that RA may regulate several phases of pancreas development by cooperation with the GATA4 and GATA6 TFs, which are sensitive to RA signaling in hPSC derived β cell differentiation protocols. To follow up on this finding, our groups leveraged a well-characterized retinoic acid signaling dominant negative (*RARdn^fl^*) to impair RA signaling (Rosselot et al., 2010, Rajaii et al., 2008, Blumberg et al., 1997, Damm et al., 1993) within the pancreas using *Neurog3Cre*, *Pdx1*Cre and *Pdx1CreEsr1*, to demonstrate that RA signaling in important after pancreas specification and particularly impacts endocrine specification and function (Lorberbaum et al., 2020). Defining potential interactions between RA signaling and other factors, however, was outside the scope of that work.

In this study we have leveraged this same RA dominant negative with a GATA6 floxed allele (*Gata6^fl/fl^*) in a tissue specific knockout model driven by *Neurog3Cre* to examine the potential interaction between RA signaling and GATA6 during endocrine progenitor specification. *Neurog3* is required for the emerging endocrine population of the pancreas and also marks the divergence of lineage fate of pancreatic GATAs, as GATA4 becomes restricted to exocrine progenitors and GATA6 becomes restricted to endocrine progenitors (Decker et al. 2006). We completed an unbiased transcriptomic analysis facilitated by bulk RNA-sequencing during endocrine specification using this model and identified a significant reduction in major islet hormones such as *Ins1/2* and *Gcg*, but not *Sst*. We confirmed these transcript changes with morphometric quantification of immunofluorescence in which we counted significantly fewer β cell, a trending loss of α cells, and no change in δ cells. Interestingly, we found most of these defects had recovered by postnatal day (P)2, although compound mutant mice were mildly hyperglycemic compared to singly mutants and controls. This hyperglycemia further resolves into adulthood. To determine if the developmental defects were β-cell specific, we generated an analogous compound mutant line driven by *Ins1Cre* to target β-cells rather than all endocrine cells. These β-cell specific mutant mice were euglycemic at postnatal stages with normal hormone levels and remained metabolically healthy through 3 months of age. Taken together, these data indicate that the interaction between RA signaling and GATA6 occurs during endocrine progenitor specification prior to β cell formation and impacts postnatal blood glucose regulation that resolves later in life. To better define how RA signaling and GATA6 might work together within endocrine progenitors, we leveraged our in-house human stem cell (SC) differentiation protocol to generate pancreatic endocrine progenitor specification (SC-PEP) and identified a physical interaction between RARα and GATA6 using proximity ligation assay, indicating a conserved mechanism by which these factors interact in this context. Taken together, these data indicate that the newly identified interaction between RA signaling and GATA6 during pancreatic endocrine progenitor specification is important for islet development and provides insight into the conserved mechanisms by which pancreatic endocrine progenitors are generated in mice and humans.

## Results and Discussion

### Simultaneous RA inhibition and GATA6 deletion disrupts endocrine progenitor specification

We sought to use our flexible RA-inhibition model to examine how RA signaling and GATA6 might intersect during murine pancreas development and impact endocrine function. Importantly, this RA dominant negative works in a dose dependent manner (Rosselot et al., 2010) and our group has already established that inhibition of RA signaling with two copies of the RA dominant negative within endocrine progenitors leads to significant endocrine phenotypes (Lorberbaum et al., 2020). To follow up this report, we have sought to determine novel RA-interacting partners during endocrine progenitor specification. To allow for more careful analysis of potential interactions so that the RA inhibition did not overwhelm or preclude careful analysis, we opted to partially inhibit RA signaling with a single copy of the dominant negative allele to simultaneously delete GATA6 using an established GATA6 floxed allele during endocrine progenitor specification (*Neurog3Cre; RARdn^fl/+^; Gata6^fl/fl^) (Xuan et al., 2012). Neurog3* is detectable as early as E9.5 prior to the primary transition in mice and then reaches maximum expression after E12.5 as the secondary transition occurs at which point it sets of a signaling cascade that generates a robust population of endocrine cells that will become the adult islets of Langerhans (Gradwohl et al., 2000).

To examine if endocrine specification was impacted by simultaneous inhibition of RA signaling with GATA6 knocked out, we completed an unbiased transcriptomic analysis with bulk RNA-sequencing from whole pancreas to capture gene expression changes during after the height of the secondary transition at E16.5. Our principal component analysis demonstrates that, as expected, *Neurog3Cre; Gata6^fl/fl^* samples were largely indistinguishable from *NonCre* controls (Fig 1a, orange and blue). We also found that *RARdn^fl/+^* did impact overall gene expression compared to the *NonCre* samples (Fig. 1a and supplemental file 1), which emphasizes RA’s important role in pancreas development. This is also in line with our previous report that examined *Neurog3cre; RARdn^fl/fl^* E16.5 pancreas(Lorberbaum et al., 2020) Interestingly, knocking out GATA6 in the presence of the RARdn created the most variance between genotypes (Fig 1a, green vs. red). Previous reports demonstrate partial redundancy between GATA6 and GATA4 during pancreas development prior to the secondary transition(Carrasco et al., 2012, Xuan et al., 2011, Decker et al., 2006), so we also examined whether deleting a copy of GATA4 might impact our results and found that *Neurog3Cre; RARdn^fl/+^; Gata6^fl/fl^; Gata4^fl/+^* compound mutants did not generate major differences compared to the *Neurog3Cre; RARdn^fl/+^; Gata6^fl/fl^* samples as expected (Fig. 1a purple vs. green).

**Figure 1.**
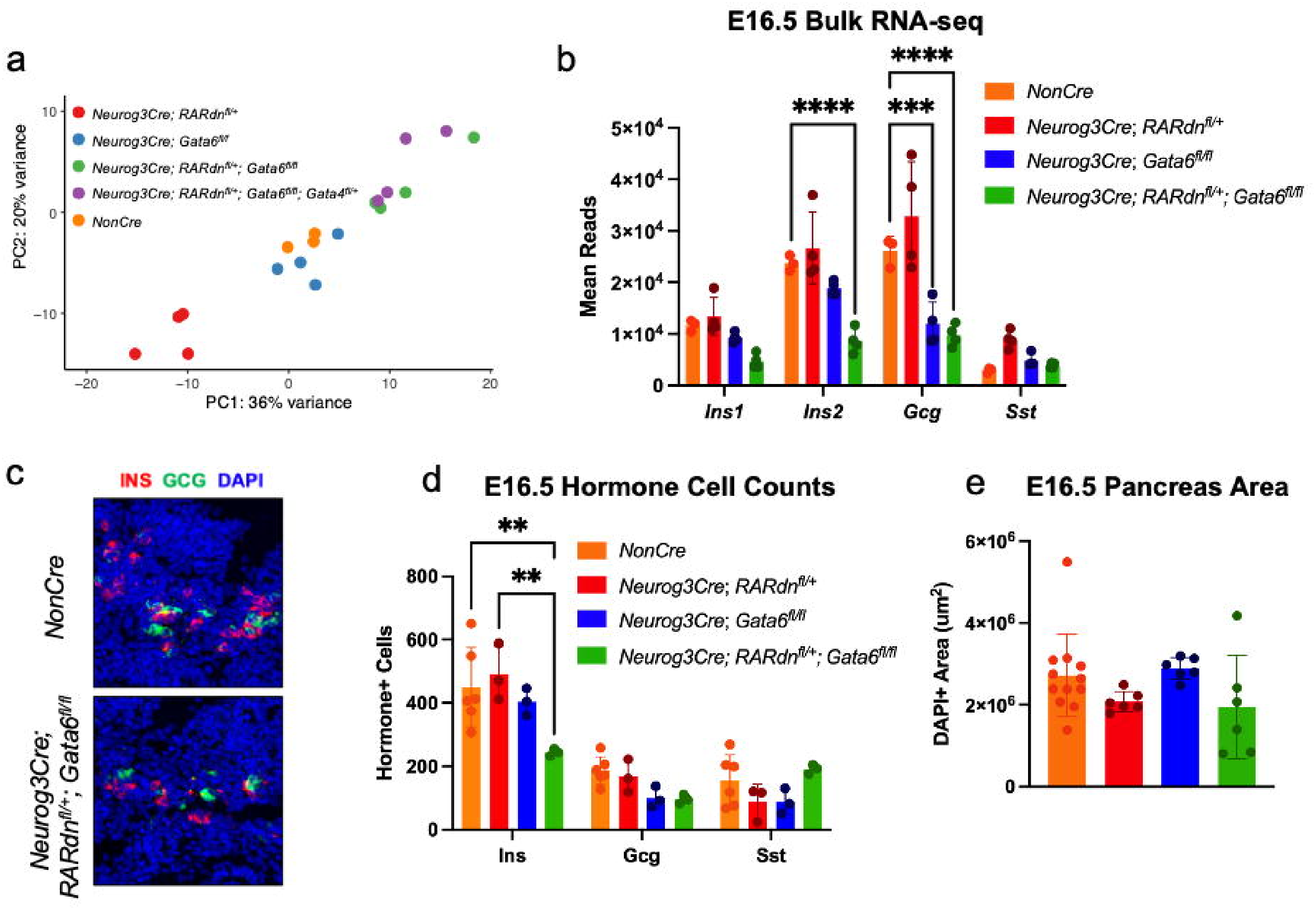
Simultaneous RA inhibition and GATA6 deletion disrupts endocrine formation by E16.5. (a) Principal component analysis of E16.5 bulk RNA-sequencing. (b) Transcript expression of hormones from RNA-sequencing with selected significance values compared to *NonCre*. Additional significance presented in Fig S1. (c) Representative IF staining from E16.5 embryo sections and its (d) quantification. (e) Quantification of DAPI+ area from (c-d). Two-way ANOVA was performed with Tukey’s post hoc test; statistical significance is indicated by ****P < 0.0001 for both (b & d).

We next sought to determine if endocrine hormone genes were significantly impacted in compound mutants. *Ins1/2, Gcg,* and *Ghrl* were most significantly reduced in the compound mutants and compared to *NonCre or* the *Neurog3Cre; RARdn^fl/+^* samples (Fig 1b, S1). We identified a similarly significant reduction in *Gcg* expression in *Neurog3Cre; Gata6^fl/fl^* samples compared to *NonCre* controls, likely indicating an early role of GATA6 in α cells, where this transcription factor has been shown to regulate Glucagon gene expression (15539431). In line with our previous findings(Lorberbaum et al., 2020), even a single copy of the *RARdn* led to increased expression of *Somatostatin (Sst)* and the somatostatin receptor, *Sstr5*, at E16.5 which are both indicative of δ cell development (Fig. 1b, S1). Upon identifying significantly altered mRNA expression of the major endocrine hormones of *Ins1/2, Gcg,* and *Ghrl* in our compound mutants (Fig. 1b, Fig S1a, and supplemental file 1), we then quantified endocrine cells using immunofluorescent staining at this stage and found similar reductions in β-cells and decreasing trends in α-cells (Fig 1c-e). We did not see an increase in δ cells, which is again in line with our previous findings and suggests that there is misexpression of *Sst* RNA in non-δ cells (Lorberbaum et al., 2020),

While the interaction between RA and GATA6 was apparent after the height of EP specification at E16.5, we wondered if defects might occur earlier in compound mutants. To address this, we examined RNA expression of endocrine hormones at early phases of endocrine progenitor specification with RNA isolated from whole pancreas at E13.5. These compound mutants had trending, but not significant, reductions of *Ins1/Ins2* and *Ghrl* expression (Fig S2). At this early point in endocrine development there are limited numbers of cells expressing hormones which led to inconclusive and insignificant cell counts upon immunofluorescence staining. So, while potential subtle defects are beginning to appear by E13.5 in β and ε progenitors, we decided to focus our analysis on E16.5 and later timepoints to better understand the impact of RA/GATA6 interactions.

### RA/GATA6 inhibition during endocrine progenitor specification leads to postnatal hyperglycemia that resolves in adults

The next step to better define the timeline of when and where RA and GATA6 might interact was to investigate if the E16.5 molecular defects led to functional deficits after birth and in adults. The first timepoint we chose to assess endocrine cell function was at postnatal day (P) 2, as pups begin drinking milk and have their first need to regulate their blood glucose. We conducted timed matings and collected the body weights, blood glucose, and pancreas of the P2 pups to assess potential changes. Compound mutants were growing at similar rates compared to littermate controls (Fig. 2a) but were hyperglycemic during *ad lib* blood glucose measurements (Fig. 2b). We performed RT-qPCR from isolated pancreata to determine if hormone transcripts were altered and found no significant changes in *Ins1/2* or *Gcg*, but did uncover potentially higher *Sst* expression in compound mutants (Fig. 2d). The misexpression of *Sst* RNA could potentially explain the hyperglycemia of these mice as *Sst* could be either expressed in the incorrect cell type or be expressed at higher amounts promoting the inhibitory actions of the somatostatin hormone. The variability in P2 samples could be due to a number of complicating factors, most notably these samples were not controlled by littermates.

**Figure 2.**
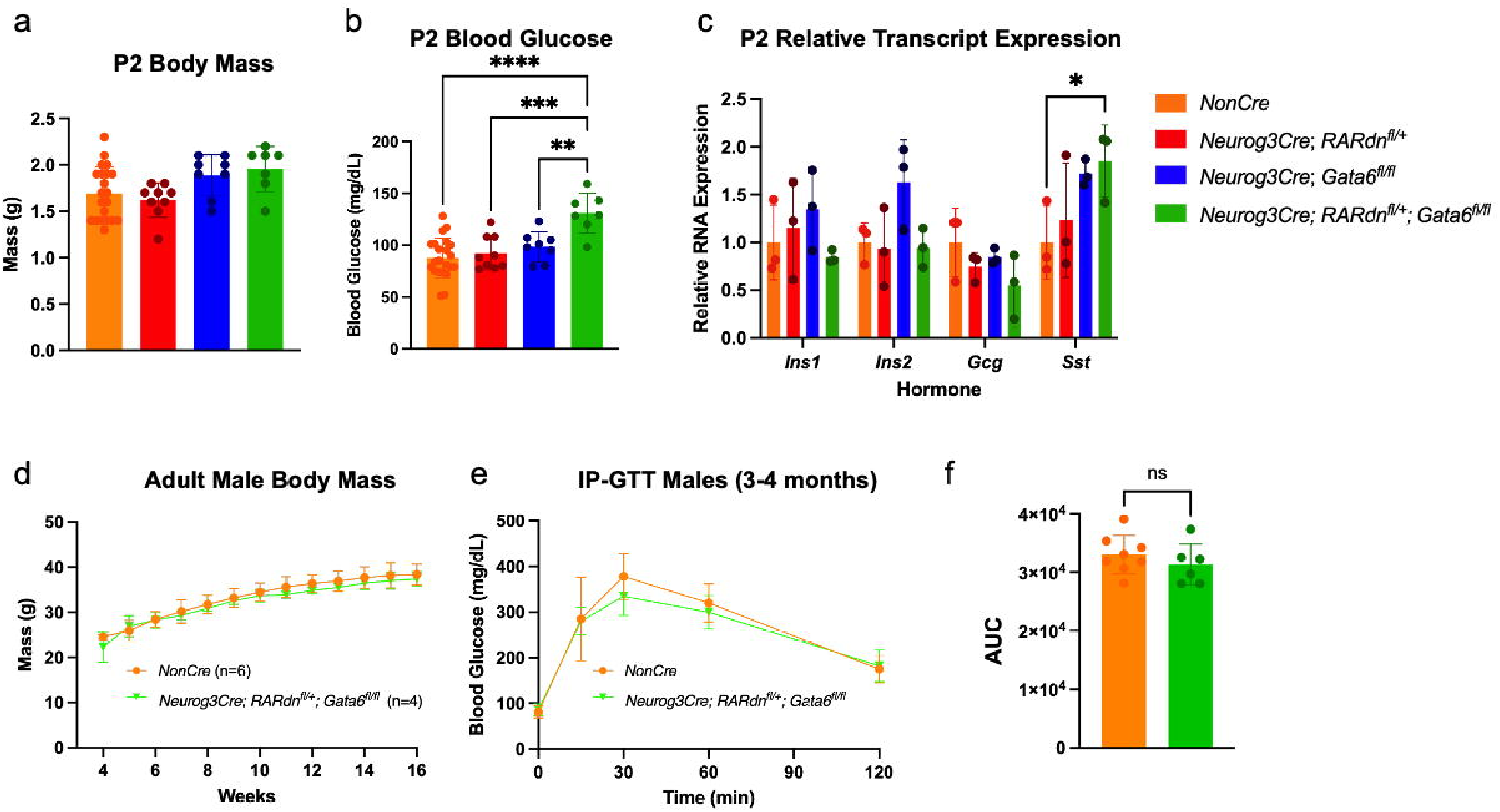
Developmental endocrine defects associated with RA/GATA6 disruption are relieved in adults. Postnatal day 2 mice (a) body mass, (b) blood glucose, and (c) transcript expression by RT-qPCR. Adult male mice (d) body mass and (e) intraperitoneal glucose tolerance tests; (f) area under the curve of (e). One- and two-way ANOVAs were performed where appropriate with Tukey’s post hoc test for (a-c); statistical significance is indicated by ****P < 0.0001. Welch’s t-test were performed for AUC (f).

Despite these defects, mice survived into adulthood with no noticeable changes in mass (Fig 2e). When challenged with an intraperitoneal glucose tolerance test (IP-GTT) between 3-4 months of age, compound mutant mice performed just as well as *NonCre* controls (Fig 2f-g). We predict that compensatory mechanisms allow these compound mutants to remain euglycemic after being hyperglycemic at P2. Defining these mechanisms intrigues our group and we are currently working to address these questions.

### RA signaling and GATA6 intersect during endocrine progenitor specification

The differentiation defects observed at E16.5 and functional defects at P2 led us to wonder about the timing of RA/GATA6 action and if it might occur in β cells after EP specification. To address this possibility, we generated compound mutants driven by *Ins1Cre* and examined them just after birth at P2 to complement our analysis with *Neurog3Cre* and determine if the intersection between RA and GATA6 might be explained by a β-cell, rather than EP, defect. Unlike our experiments with *Neurog3cre* at P2, we found normal blood glucose regulation occurs in β-cell specific compound mutants (Fig 3b). This was accompanied by healthy mass that all corresponded with *Ins2, Gcg, and Sst* not being impacted in *Ins1Cre;RARdn^fl/+^;Gata6^fl/fl^* mutants (Fig 3a & c). We did observe an insignificant trend of reduced transcript expression of *Ins1*, which is attributable to the *Ins1Cre*, a heterozygous knock-in at the *Ins1* locus that should result in a loss of mRNA expression (Fig 3c). To further confirm that disrupting RA signaling and knocking out GATA6 in β cells did not affect regulation of blood glucose, we challenged adult mice with IP-GTTs and found these mice were able to respond to a glucose challenge and remained euglycemic, indicating that disrupting RA signaling and GATA6 in β-cells does not impair development or function and that the primary timepoint during which RA and GATA6 work together is during EP specification.

**Figure 3.**
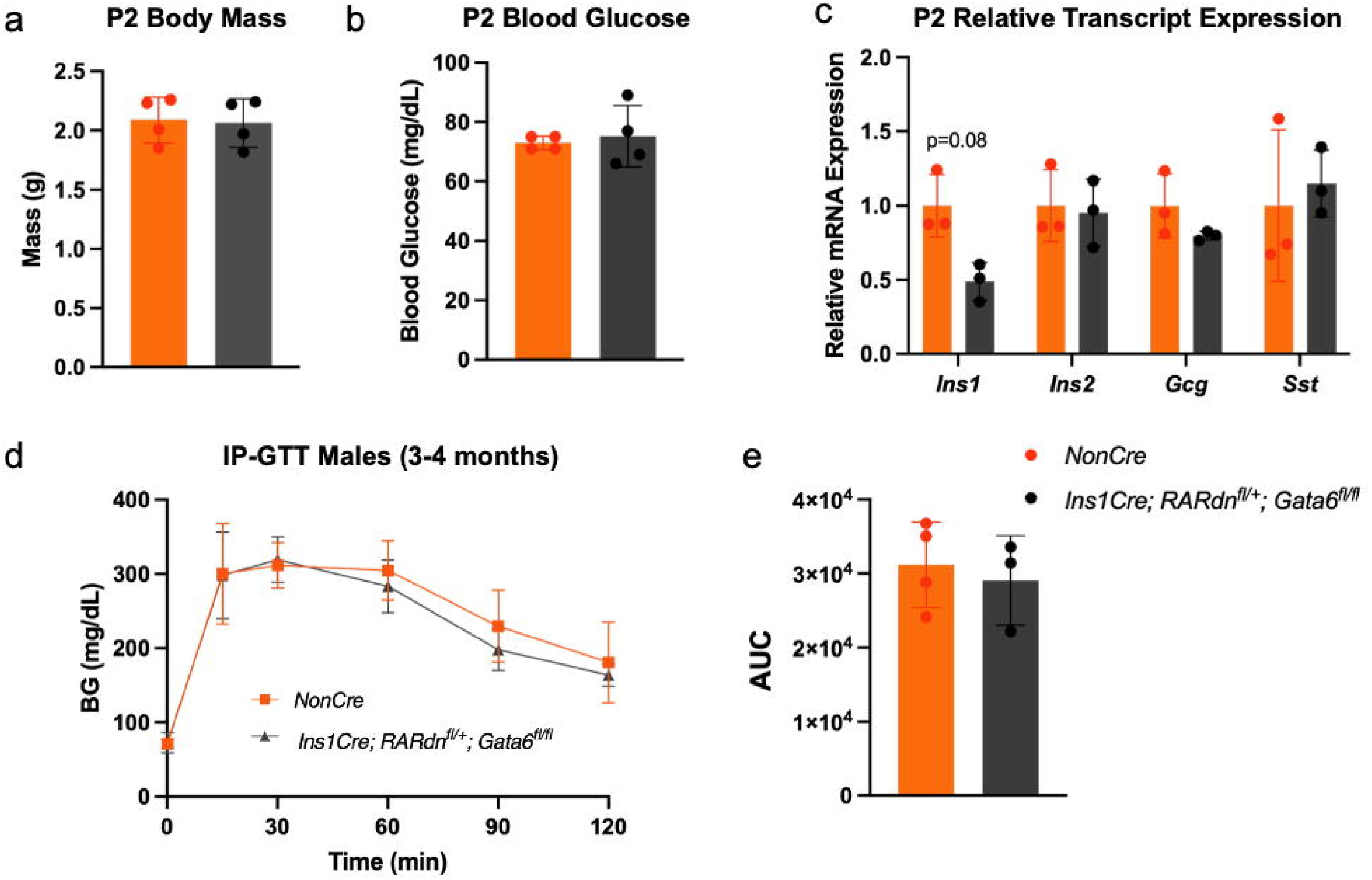
Defects associated with RA inhibition and GATA6 deletion likely arise during endocrine progenitor specification. Postnatal day 2 mice (a) mass, (b) blood glucose, and (c) transcript expression by RT-qPCR. Adult male mice (d) intraperitoneal glucose tolerance tests and its corresponding (e) area under the curve. Welch’s t-test were performed for (a,b, & e). Two-way ANOVA was performed with Tukey’s post hoc test for (c).

### GATA6 and RARα are closely associated in hPSCs-derived pancreatic endocrine progenitors

Findings in our mouse model provided insight that RA signaling and GATA6 are likely working together during endocrine progenitor specification to define proper endocrine cell fate decisions.

To investigate the potential interaction between RARα and GATA6 in a human model of endocrine lineage specification, we differentiated human pluripotent stem cells (hPSCs) into pancreatic endocrine progenitor cells (PEPs) using a stepwise differentiation protocol(Bandral et al., 2026) (Fig 4a). Differentiation of hPSCs into PEPs was performed under standard culture condition that required retinoic acid (RA) during stage 3 and 4 to promote posterior foregut and pancreatic progenitor (PP) specification and is maintained during stage 5 for generating PEPs (Fig 4a, Fig S3 a-b). At the end of stage 5, PEP cells acquire expression of key endocrine markers, including PDX1, NKX6.1, NEUROD1, and NEUROG3 (Fig 4b, Fig S3c). To determine whether RARα and GATA6 are in proximity on one another, we performed proximity ligation assays (PLA) to visualize their spatial association. PLA assays revealed abundant nuclear PLA puncta, indicating between RARα and GATA6 within the nucleus (Fig 4d-e). Importantly, no-primary antibody negative control and single antibody controls exhibited minimal background fluorescence, confirming robustness and specificity of the PLA signal (Fig 4d, Fig S3d). The number of puncta per nucleus was significantly higher in the RARα:GATA6 condition compared to no-primary antibody and single antibody controls (Fig 4e). Collectively, these findings demonstrate that RARα and GATA6 are closely associated in the nuclei of SC-derived PEP cells, providing the first evidence of potential functional interaction between the RA signaling transcriptional effector RARα and lineage-defining transcription factor GATA6 during pancreatic endocrine development. These results support and validate a stem cell differentiation model in which RARα and GATA6 jointly contribute to transcriptional programs that regulate endocrine lineage specification.

**Figure 4.**
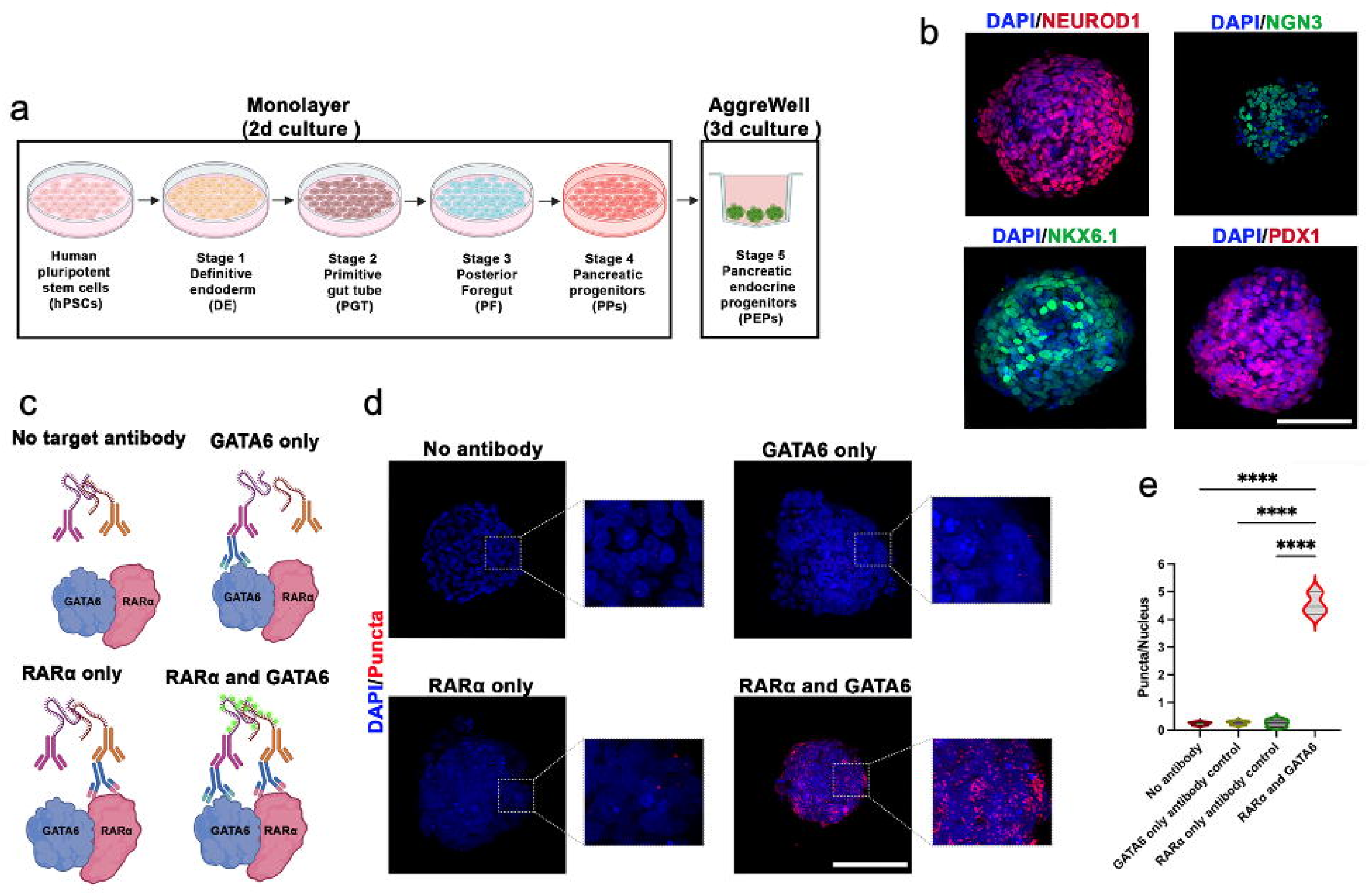
Characterization of hPSCs derived PEPs and detection of GATA6–RARα protein interactions using proximity ligation assay (PLA). (a) Schematic representation of the differentiation protocol for generating PEP clusters from hPSCs (b) Immunofluorescence images of characterization of key PEP markers, DAPI (blue), NEUROD1 and PDX1 are shown in red, whereas NGN3 and NKX6.1 are shown in green. Scale bar = 100 µm (c) Schematic experimental representation of the PLA strategy used to detect GATA6–RARα protein interactions (d) Representative merged immunofluorescence images of PLA performed in hPSC-derived PEP clusters (e) Quantification of PLA-positive puncta per nucleus across all the experimental conditions. Each data point represents average of 5 clusters from an independent biological replicate. Statistical significance is indicated by ****P < 0.0001.

Our results have identified a novel intersection between RA signaling and GATA6 that contributes to endocrine progenitor specification in murine pancreas development. We are particularly interested in both the mechanisms by which this interaction takes place, as proximity ligation assay indicates RARα and GATA6 are within close proximity during human endocrine progenitor specification, and how mice are able to compensate when this interaction is disrupted as determined in our *in vivo* models. We also plan to more deeply examine the RARα/GATA6 interaction observed in the human endocrine differentiations. This *in vitro* model will also be useful to determine how these transcription factors work together to regulate downstream target genes which are likely also important for pancreatic islet differentiations and could reveal novel targetable pathways for improving SC-islet differentiation protocols which are increasingly being seen as a viable strategy to treat patients with challenging cases of type 1 diabetes.

## Materials and Methods

### Animal models

Mice were maintained under PRO00012861 as approved by the University of Michigan Institutional Animal Care and Use Committee. All animals were bred on a mixed C57Bl6/129SV genetic background and group housed by sex with up to five siblings in each cage with constant access to food and water at room temperature (22°C). Cages were changed once every week. Euthanasia was performed by CO2 inhalation and by cervical dislocation as a secondary method of euthanasia. For timed matings, the identification of a vaginal plug in the morning was defined as E0.5. The male was removed from the cage, and the female was monitored to ensure pregnancy until sacrifice. All mice and embryos were genotyped with primers listed in Table S1 using standard PCR with Go Taq DNA Polymerase Mastermix (Promega). All mice used are available from Jackson Laboratories: Tg(Neurog3-cre)C1Able/J (005667; RRID:IMSR_JAX:005667), Gt(ROSA)26Sortm1(RARA*)Soc/HsvJ (029812 RRID:IMSR_JAX:029812) Gata6^tm2.1Sad/J^ (RRID:IMSR_JAX:008196); B6(Cg)-Ins1tm1.1(cre)Thor/J (RRID:IMSR_JAX:026801).

### Immunofluorescence and morphometric analyses

Tissues were fixed in 4% paraformaldehyde (PFA) for 4h at 4°C, washed in ice-cold 1× PBS, and incubated in 30% sucrose overnight at 4°C. The next day, samples were incubated in a 1:1 solution of optimum cutting temperature compound (OCT) to 30% sucrose for 30 min, 100% OCT for 10 min, and frozen on dry ice. Blocks were sectioned (10 μm) for immunofluorescence. All antibodies used in this study are listed in Table S2. In brief, samples were blocked in 5% normal donkey serum for 1 hour and incubated with primary antibodies overnight at 4°C. The next day, they were washed in PBS-T and incubated in secondary antibodies for 2 hours, washed in PBS-T, and mounted using ProLong Glass Antifade Mounting media. For prolonged storage for more than 2 weeks, nail polish was used to seal the edges of coverslips and slides were stored at 4°C.

For protein quantification, the pancreas was completely sectioned, and every fifth slide was stained and quantified for E16.5 samples which were sectioned as whole embryos without further dissection of the pancreas. Images were obtained at 20× magnification using a Leica DM5500 B and APEXVIEW APX100 microscope. DAPI-positive pancreas area was measured and was not significantly different between control and mutant samples. At E16.5, individual hormone-positive cells were counted manually using FIJI or Adobe Photoshop counting tools. Antibody information can be found in Table S2. All quantification was performed blinded to genotype.

### RNA extraction and RT-qPCR

Whole pancreata were microdissected and PEP clusters were generated from hPSCs. Total RNA was extracted from both samples using the RNeasy Mini Kit (Qiagen) and eluted in 30 μl RNAse-free H_2_O. For cDNA synthesis, 200 ng of total RNA was used to generate cDNA using the iScript cDNA Synthesis Kit (Bio-Rad). cDNA was then diluted in RNAse free H2O to 1 ng/μl, and 4 ng cDNA was used in each RT-qPCR reaction using the SsoAdvanced Universal Probes Supermix (Bio-Rad) with qPCR primers (Table S1) and TaqMan probes (Table S2). Reactions were run on the Bio-Rad CFX96 Real-Time PCR Detection System. Gene expression levels in whole pancreas sampels were normalized to Actb whereas gene expression in SC-PEP clusters was normalized to TBP. Relative expression was quantified using the 2−ΔΔCt method. For whole pancreas, control samples were averaged and set to 1 to determine gene expression changes in mutants.

### Bulk RNA-sequencing

RNA was extracted as described above and quality was checked by obtaining RNA integrity numbers (RINs) using the eukaryote Total RNA Nano Kit for the Agilent 2100 Bioanalyzer. E16.5 samples with RINs ≥8.0 were subjected to RNA-sequencing using the NovaSeq 6000 for paired-end sequencing (2×150), from poly-A selected total RNA, by the University of Colorado Cancer Center Genomics and Microarray Core Facility. Reads were quality checked using FastQC and subjected to Cutadapt to trim adapters. These reads were then aligned to Mm10 using STAR and gene level counts were generated using featureCounts. Files were converted to required file types using SAMtools (Li et al., 2009). Differential gene expression was examined using the DESeq2 package (Love et al., 2014) in RStudio.

### Mouse body weight and blood glucose measurements

P2 mice, at time of dissections, were weighed and then their blood was collected to measure ad lib blood glucose levels. To ensure consistency between litter feeding schedules, all dissections were conducted in the morning. For adult mice, weekly body weight collection started at time of weaning (3 weeks) until 16 weeks of age, which corresponds with the last time point conducted for the glucose tolerance tests.

### Glucose tolerance tests

Mice were fasted overnight (∼16 h) and blood glucose was measured from tail vein blood for a 0 min time point just before a 2 mg D-glucose/gram mouse mass intraperitoneal injection. Blood glucose was monitored at 15, 30, 45, 60 and 120 min after injection. All blood glucose measurements were completed using the Contour Next Ez blood glucose monitor with Counter Next test strips.

### Quantification and statistical analysis

Graphs and statistical analyses were generated using GraphPad Prism 11. Statistical analyses include n values (biological replicates), statistical tests and significance based on either P-value/P-adjusted value/q-value, which are detailed in the figure legends. For mouse analyses, each n value represents a different animal. Analyses were performed with littermate controls, when available. Gender was not assessed for any embryonic studies, but all adult mouse glucose tolerance tests were completed on male mice. The E16.5 RNA-seq experiments were analyzed by the DESeq2 platform that reports both P-value and P-adjusted, with the latter being used as a significance cutoff at Padj≤0.05 as defined by the Benjamini-Hochberg procedure, which corrects for multiple hypothesis testing.

### Cell culture and hPSC to PEP differentiation

hPSCs were maintained, passaged, and differentiated into pancreatic endoderm progenitors (PEPs) following the previously published protocols(Bandral et al., 2026, Zanfrini et al., 2024, Jarc et al., 2024). All culture conditions, media preparations, differentiation and PEP cluster formation steps were followed as described.

### Wholemount immunofluorescence of SC-derived cells

The complete protocol for wholemount immunofluorescence was performed in 1.5 mL tubes. PEP clusters were fixed overnight at 4°C in 4% paraformaldehyde (PFA), followed by a brief wash with PBST (0.1% Triton X-100 in PBS) and permeabilized for 24 h at room temperature using the eBioscience Foxp3 buffer set (Cat. No.: 00-5523-00). After permeabilization, clusters were washed with PBST for 5 min. Following the wash, clusters were blocked with blocking buffer (5% donkey serum in 0.3% Triton X-100) for 1 h and incubated with primary antibodies diluted in dilution buffer (2.5% donkey serum in 0.3% Triton X-100) overnight at RT. Clusters were then washed twice (5 min each) with PBST and incubated with secondary antibodies diluted in dilution buffer (2.5% donkey serum in 0.3% Triton X-100) at RT for 1 h. After secondary antibody incubation, clusters were washed three times with PBST (5 min each) and stained with 10 mg/mL DAPI in PBST for 15 min in the dark, followed by three washes (5 min each) with PBST. During the last wash, the PBST was aspirated until 10 µL was left. An equal volume of mounting medium was added to the tubes and mixed. Finally, the clusters were placed in a glass-bottom dish (Cellvis, Cat. No.: D35-20-1.5-N) and covered with a coverslip. Imaging was performed using a Leica Stellaris 8 confocal microscope. Image processing was performed using Fiji.

### Proximity ligation assay

At the end of the PEP stage, clusters were fixed overnight at 4°C in 4% paraformaldehyde (PFA), followed by a wash with PBST (0.3% Triton X-100 in PBS). Subsequently, clusters were permeabilized for 24 h at room temperature using the eBioscience Foxp3 buffer set (Cat. No.: 00-5523-00). Following permeabilization, clusters were washed with PBST for 5 min. After washing, clusters were blocking for 1 h using the blocking solution supplied with the Duolink® In Situ PLA kit (Sigma-Aldrich, Cat. No. DUO92105) at 37°C. Clusters were then incubated with primary antibodies against RARα (1:50, Sigma, WH0005914M1) and GATA6 (1:250, Cell Signaling Technology, 5851S).

Proximity ligation assays were performed using the Duolink® In Situ PLA kit (Sigma-Aldrich, Cat. No. DUO92105), following the manufacturer’s instructions. DAPI was used for nuclear staining. Finally, clusters were processed for immunofluorescence imaging. Z-stack images of the clusters were acquired using a Leica Stellaris 8 confocal microscope. Z-stacks were processed using ImageJ/Fiji software. Nuclei were manually counted, and PLA-positive puncta were quantified using the ImageJ-based analysis approach described by Hegazy et al., Curr Protoc., 2020. The number of PLA puncta was normalized to the total number of nuclei to determine the average PLA signal per nucleus. Data were plotted and statistically analyzed using GraphPad Prism.

---

**Supplemental File 1. E16.5 RNA-sequencing differentially expressed genes.** Each tab represents differential expression of mutants described in Fig 1a, comparing a Non-cre control to a mutant including fold change and significance, pval and padj.

**Fig. S1.**
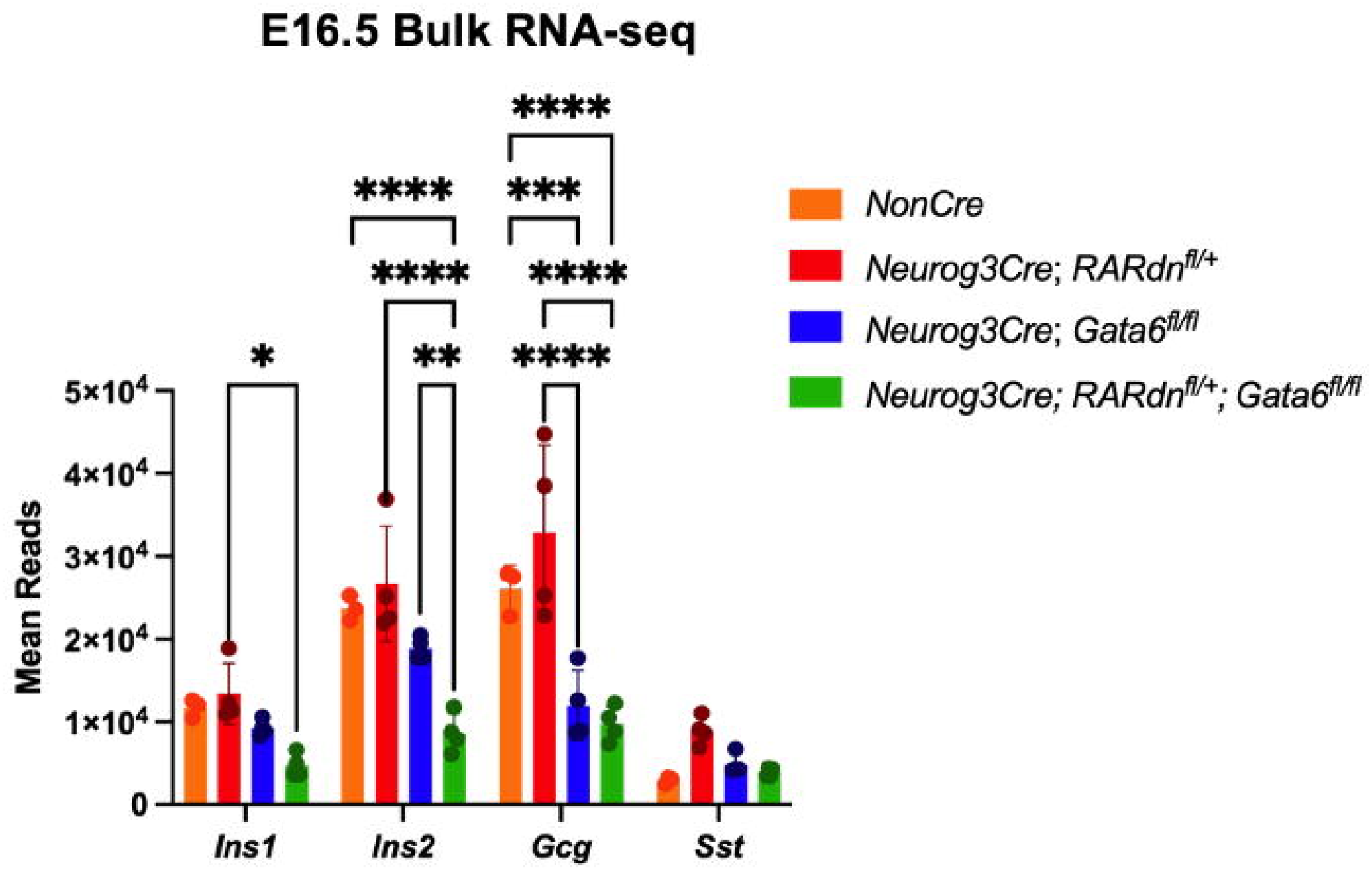
Hormone changes by transcript levels. (a) full significance of bulk RNA sequencing supporting Fig 1b. Two-way ANOVA was performed with Tukey’s post hoc test; statistical significance is indicated by ****P < 0.0001

**Fig S2.**
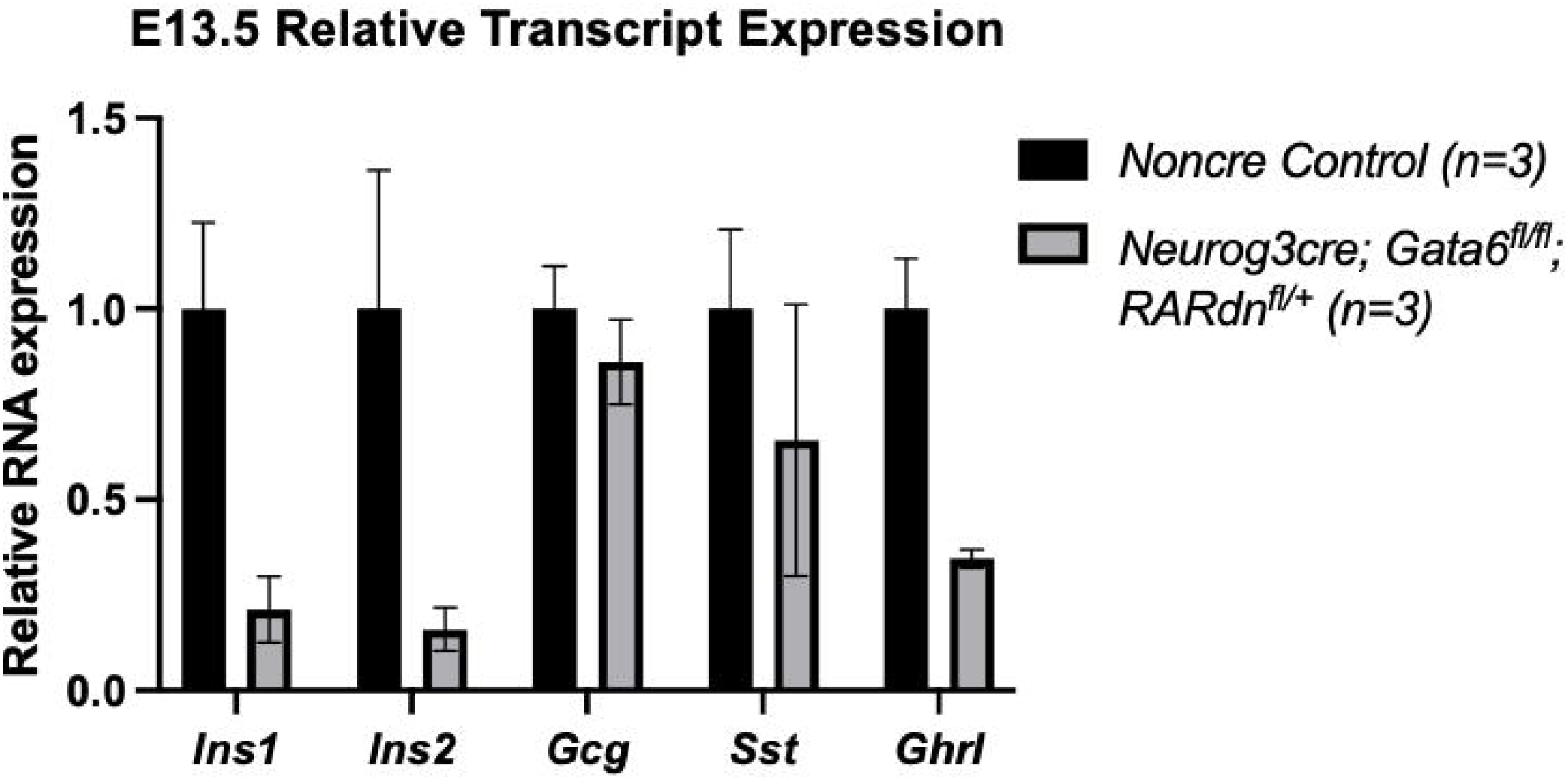
Trending, but not significant, reductions in *Ins* and *Ghrl* by E13.5. RT-qPCR of selected hormones in compound mutants compared to Noncre controls.

**Figure S3.**
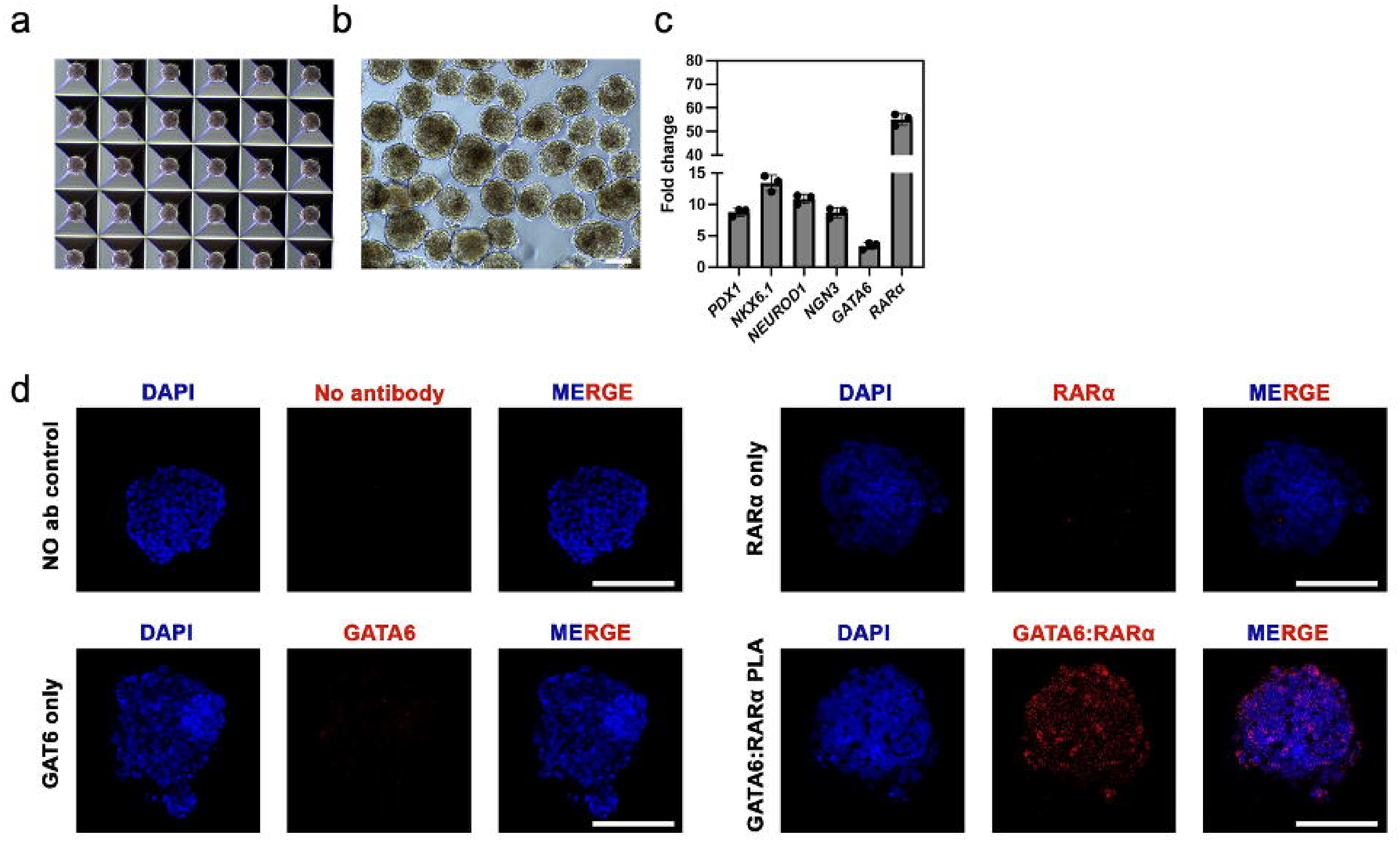
Morphological and gene expression analysis of hPSC-derived PEP clusters, and detection of GATA6–RARα protein interactions by proximity ligation assay (PLA): (a) Representative images of an AggreWell plate showing PEP clusters (b) Representative brightfield images of PEP clusters following removal from AggreWell plates (c) Housekeeping gene normalized gene expression analysis of GATA6, RARα, and key PEP markers in hPSCs derived PEP clusters, normalized to housekeeping gene (d) Representative single channel and merged immunofluorescence images of PLA performed in hPSC-derived PEP clusters. Scale bar = 100 µm.

