## Supplemental Table 1 for "An intersection between retinoic acid signaling and GATA6 regulates pancreatic endocrine specification and function"

### Table S1 — Genotyping and quantitative real time PCR primers

| Species | Assay | Primer Name | Sequence |
| --- | --- | --- | --- |
| Mouse | PCR | Neurog3cre_F | CGT GCA GTG ACC TCT AAG TCA G |
| | PCR | Neurog3cre_R | GTG AAA CAG CAT TGC TGT CAC TT |
| | PCR | General cre_F | CTG CCA CGA CCA AGT GAC AGC |
| | PCR | General cre_R | CTT CTC TAC ACC TGC GGT GCT |
| | PCR | RARdn_F | ATT GAG ACC CAG AGC AGC AG |
| | PCR | RARdn_R | CCC CAT AGT GGT AGC CTG AG |
| | PCR | RosaWT_F | AAG GGA GCT GCA GTG GAG TA |
| | PCR | RosaWT_R | CCG AAA ATC TGT GGG AAG TC |
| | PCR | Gata6_F | GTG GTT GTA AGG CGG TTT GT |
| | PCR | Gata6_R | GTG GTT GTA AGG CGG TTT GT |
| Human | qPCR | TBP_F | TATCGTGGTCACACTTGTTGAG |
| | qPCR | TBP_R | ACCATCCTCTGAGACCGTTTT |
| | qPCR | PDX1_F | GGAGAAAGATGGACCCCTGG |
| | qPCR | PDX1_R | CAGCCTCTACCTCGGAACAG |
| | qPCR | NKX6.1_F | ATTCGTTGGGGATGACAGAG |
| | qPCR | NKX6.1_R | CGAGTCCTGCTTCTTCTTGG |
| | qPCR | NEUROD1_F | AGGCAGCCCTTTGGGTACTA |
| | qPCR | NEUROD1_R | TTGATCCCCTGTTTCTTCCA |
| | qPCR | NEUROG3_F | TGGGTGCTAAGGGTAAGGGA |
| | qPCR | NEUROG3_R | CAGCCAGGGAGAAGCAGAAG |
| | qPCR | RAR α _F | GGGGGAATCCTGAATCGAGC |
| | qPCR | RAR α _R | CTGTGATGCTGCTCAGGTGT |
| | qPCR | GATA6_F | CTTCTCTCCGCGCCTGG |
| | qPCR | GATA6_R | CTGGAAAGGCTCTGGAGTCG |
