## Supplemental Table 2 for "An intersection between retinoic acid signaling and GATA6 regulates pancreatic endocrine specification and function"

Table S2 — Antibodies and probes

| | **Antibody** | **Dilution** | **Source** | **Identifier** |
|---|---|---|---|---|
| Primary antibodies | DAPI (4’,6-diamidino-2-phenylindole) | 1:1000 | Thermo Fisher | Cat# D1306 |
| | Rabbit anti-Glucagon | 1:250 | Cell Signaling Technologies | Cat# 2760S |
| | Guinea Pig anti-Insulin | 1:10 | Dako/Agilent | Cat# IR00261-2 |
| | Rabbit anti-Somatostatin | 1:500 | Invitrogen | Cat# PA5-97200 |
| | Sheep anti NGN3 | 1:100 | R&D systems | Cat# AF3444 |
| | Mouse NEUROD1 | 1:200 | Abcam | Cat# Ab60704 |
| | Goat PDX1 | 1:40 | R&D systems | Cat# AF2419 |
| | Mouse NKX6.1 | 1:100 | DSHB | Cat# F55A10 |
| Secondary antibodies | Donkey anti-Guineapig Alexa 568 | 1:500 | Jackson Immuno Research | Cat# 706-575-148 |
| | Donkey anti-Rabbit Alexa 488 | 1:500 | Invitrogen | Cat# A21206 |
| | Donkey anti-Sheep Alexa 488 | 1:500 | Invitrogen | Cat# A11015 |
| | Donkey anti-Mouse Alexa 568 | 1:500 | Invitrogen | A10037 |
| | Donkey anti-Goat Alexa 647 | 1:500 | Invitrogen | A21447 |
| Probes | | | | |
| | Taqman Probe Ins1 | | ThermoFisher | Cat# Mm01950294 |
| | Taqman Probe Ins2 | | ThermoFisher | Cat# Mm00731595 |
| | Taqman Probe Gcg | | ThermoFisher | Cat# Mm00801714 |
| | Taqman Probe Sst | | ThermoFisher | Cat# Mm00436671 |
| | Taqman Probe Ghrl | | ThermoFisher | Cat# Mm00445450 |
| | Taqman Probe Actb | | ThermoFisher | Cat# Mm00607939 |
